# Branching neurons produce rare, strong connections

**DOI:** 10.64898/2026.12.13.773733

**Authors:** Bryce W. Lowden, Aanjaneya Kumar, Jose M. Betancourt, Damon A. Clark, Christopher W. Lynn

**Author notes:** **Corresponding Author.** Correspondence and requests for materials should be addressed to C.W.L.

## Abstract

Across different animals, connections in the brain are universally heavy-tailed: compared to the average number of synapses in a connection, some rare connections are orders of magnitude stronger.^1–15^ Although these strong connections are critical for neural function, it remains unclear how neurons construct them. Here, we show that by branching during growth, neurons naturally produce heavy-tailed connections. Branching generates preferential attachment among synapses, which, in turn, leads to the emergence of strong connections. Across multiple species and neural systems, a minimal model predicts distributions of connection strength that quantitatively match large-scale connectomes.^1–8^ Moreover, the model predicts a specific relationship between synaptic connectivity and neuron morphology, which we confirm in the fruit fly brain.^1, 2^ Together, these results demonstrate how heavy-tailed distributions of connection strength may arise from the fine-scale structure of individual neurons.

## Main

Neurons and the connections between them form complex networks that are inherently physical. Across organisms, brain regions, and cell types, all neurons branch as they grow, and when branches from different neurons come into contact, they can connect by forming a synapse.^16–20^ Thus, to build a strong connection composed of many synapses, two neurons must physically touch many times. High-throughput connectomics now allows us to study these connections across the brains of different organisms.^1–15^ In the fruit fly, the average pair of connected neurons share five synapses, such that cells typically contact only a handful of times.^1, 2^ As connections strengthen to tens or hundreds of synapses, pairs of neurons become highly intertwined (Fig. 1a). Surveying the whole brain, some massive connections contain thousands of individual synapses, nearly three orders of magnitude more than average (Fig. 1b). This heavy-tailed connectivity is not unique to one fly, but instead arises in all existing connectomes spanning different flies,^3, 5, 9–11^ fish,^8^ mice,^13–15^ and worms.^6, 7, 12^ Existing explanations focus on the abstract preferential attachment of synapses,^21^ yet it remains unclear how this mechanism emerges in the brain. Thus, a central question persists: given their ubiquity, can strong connections emerge simply from the branching growth of individual neurons?

**Fig 1.**
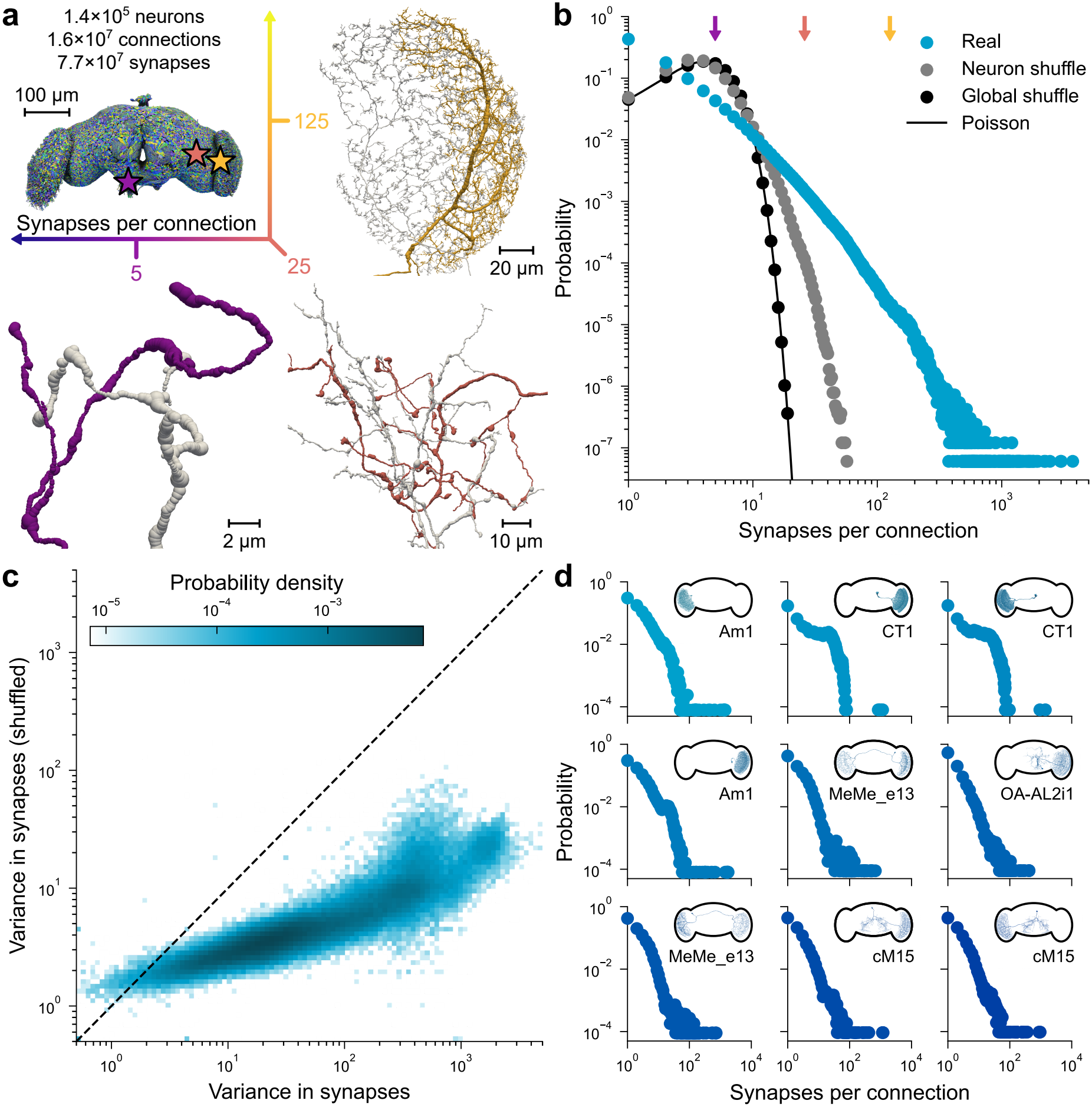
Heavy-tailed connectivity in the *Drosophila* brain. **a**, Connectome of the female adult fly brain and three example connections with 5, 25, and 125 synapses.^1,2^ Stars indicate locations of these connections within the brain. **b**, Distribution of the number of synapses in undirected connections across the fly brain (blue), after shuffling synapses among all connections (black), and after shuffling synapses among connections for each neuron individually (gray). Solid line indicates a Poisson distribution. Colored arrows correspond to the connections in panel **a**. Here and throughout the paper, for simplicity synapses are counted over undirected connections (Methods). **c**, Variance in synapse count before and after shuffling synapses among connections for individual neurons. Colors indicate the distribution over neurons in the fly brain. Dashed line defines equality. **d**, Distributions of synapses per connection for the nine neurons in the fly brain with the most connections. Insets illustrate neuron locations within the brain, with cell types written below.

### Heavy-tailed connections emerge from branching growth

Strong connections form the backbone for the brain’s impressive suite of functions,^22–24^ from sensing^15^ and motor control^7, 12, 25^ to memory^26, 27^ and learning.^28, 29^ This wiring is highly non-random: shuffle synapses among connections in the fly brain, and we do not observe a single connection with more than 20 synapses (Fig. 1b, *black*).^30^ Even if we hold the number of connections and synapses fixed for each neuron, randomizing the placement of synapses among a neuron’s connections still destroys the heavy tail (Fig. 1b, *gray*). Indeed, for the vast majority of neurons in the fly, randomizing synapse placement decreases the variance in connection strengths considerably, sometimes by over an order of magnitude (Fig. 1c). This suggests that, rather than being driven by differences between neurons, heavy-tailed distributions of connection strength arise at the level of individual cells (Fig. 1d).

Despite tremendous diversity in structure and function,^19, 20^ nearly all neurons share three common features: they grow by extending dendritic or axonal tips, branch to form tree-like structures, and connect to other neurons by building synapses.^31, 32^ Here, we seek to understand whether these minimal ingredients are sufficient to produce heavy-tailed connections. Consider the dynamics of a single dendritic or axonal tip extending from a growing neuron. At each moment in time, the tip is located near a potential synaptic partner, or “target” neuron. As the cell grows, the tip can undergo three different transformations (Fig. 2a). At rate *r*_*b*_, the tip branches to create a new independent tip; at rate *r*_*t*_, the tip transitions to a new target neuron, which (for simplicity) is selected at random; and at rate *r*_*s*_, the tip forms a synapse with the target neuron, thus creating a new connection or strengthening an existing one. In this way, the growth of the neuron as a whole reduces to a collection of tips, each of which performs a branching random walk while forming synapses at a constant rate.

**Fig 2.**
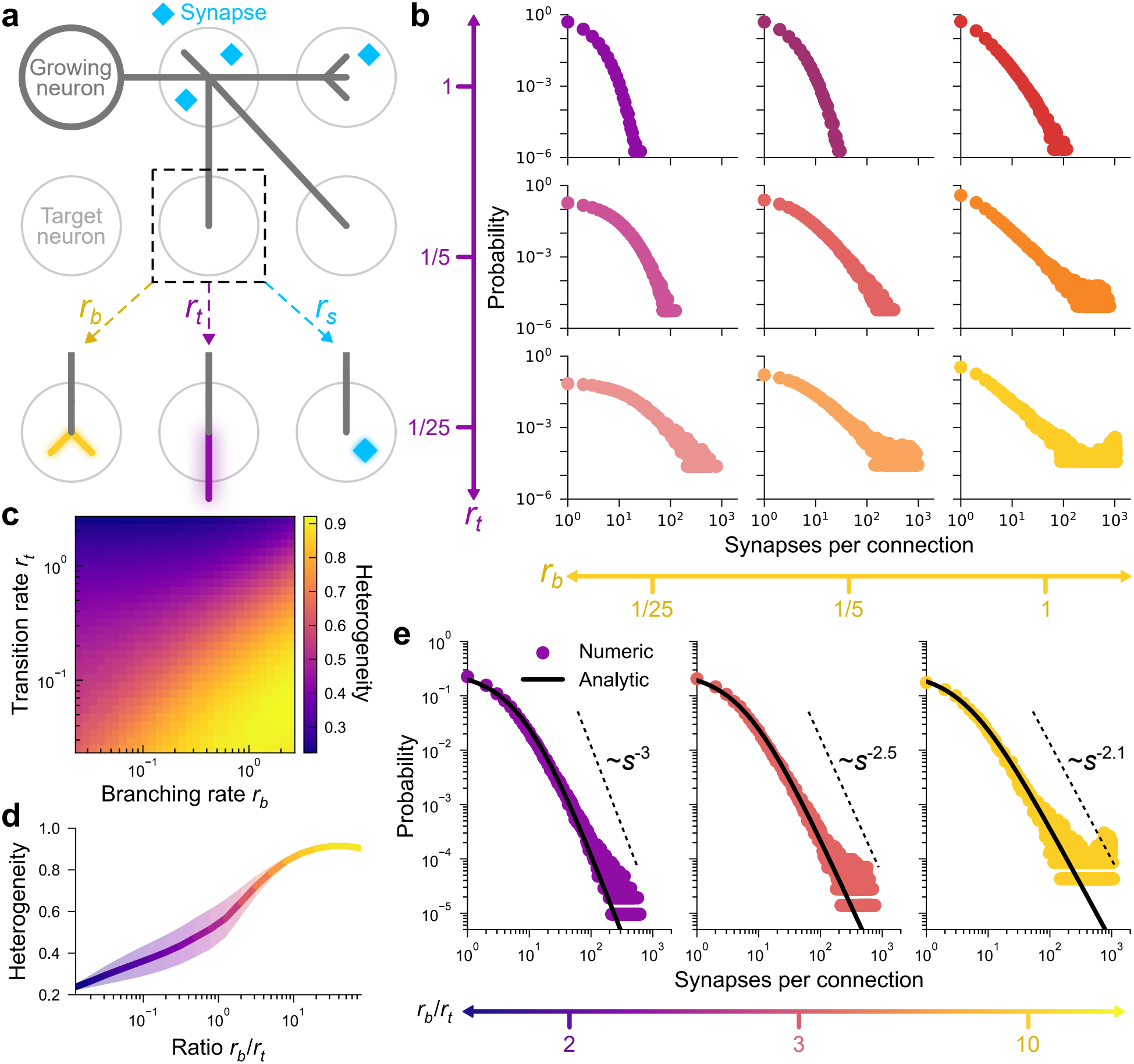
Minimal model of branching growth and synapse formation. **a**, A growing neuron is modeled as a collection of dendritic and axonal tips, each of which is located near a potential synaptic partner, or target neuron. Each tip performs a branching random walk among target neurons, branching to form a new independent tip at rate *r*_*b*_ and transitioning to a new random target neuron at rate *r*_*t*_. Tips form synapses with their current target neurons at rate *r*_*s*_ = 1, thus creating new connections or strengthening existing ones. **b**, Distributions of connection strength (synapse count) for different branching and transition rates. Simulations include *N* = 139, 255 target neurons and terminate after forming *S* = 1, 105 synapses, matching the number of neurons and average number of synapses per neuron in the fly brain (Fig. 1).^1,2^ **c**, Heterogeneity *H* in connection strengths for simulated neurons across different branching and transition rates. **d**, Heterogeneity as a function of the ratio of branching to transitioning *r*_*b*_*/r*_*t*_. Line and shaded region reflect averages and standard deviations over simulations in **c. e**, Distributions of connection strength for increasing ratios of branching to transitioning *r*_*b*_*/r*_*t*_. Points are from simulations, solid lines are mean-field analytic predictions [Eq. (1)], and dashed lines reflect power laws with the predicted exponent 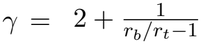. Values of *N* and *S* are the same as panel **b**, and branching occurs at a fixed rate *r*_*b*_ = 0.25. In all panels, statistics are averaged over multiple simulations (Methods).

Since time flows in arbitrary units, we are free to set the rate of synapse formation to *r*_*s*_ = 1, such that the model is defined by only two free parameters: the relative rates of branching *r*_*b*_ and transitioning *r*_*t*_. Beginning with a single tip and *N* target neurons, we simulate branching growth until *S* total synapses are formed (Methods). Despite their simplicity, these dynamics yield a wide variety of connection strength distributions *P* (*s*), where *s* counts the number of synapses in a connection (Fig. 2b).^33^ When tips transition rapidly between target cells (high *r*_*t*_), synapses do not have time to collect into strong connections (Fig. 2b, *purple*). However, when transitions are slow (low *r*_*t*_) or branching is fast (high *r*_*b*_), the neuron develops a heavy tail characterized by rare yet extremely strong connections (Fig. 2b, *yellow*). To quantify the weight of the tail, a common measure is the heterogeneity 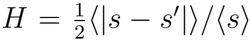, which is normalized to lie between zero (uniform connections) and one (maximally heavy-tailed), where ⟨*s*⟩ is the average connection strength and ⟨|*s* − *s*^*′*^|⟩ is the mean difference in strength (Methods).^21, 34, 35^ Sweeping over pairs of parameters *r*_*b*_ and *r*_*t*_, we observe a clear gradient in the heterogeneity of connections, with heavy-tailed connectivity emerging from fast branching and slow transitions (Fig. 2c). Indeed, heterogeneity increases monotonically with the ratio *r*_*b*_*/r*_*t*_ of branching to transitioning (Fig. 2d). Thus, with only a minimal set of mechanisms shared by most neurons, branching growth naturally produces strong connections.

### Branching growth describes real connectomes

The simplicity of the model enables analytic investigation. When tips transition between target neurons much faster than they branch (*r*_*t*_ ≫ *r*_*b*_), synapses are placed randomly. By contrast, when tips branch faster than they transition (*r*_*b*_ *> r*_*t*_), target neurons experience an exponential buildup of tips, which, in turn, accelerates the growth of strong connections. Specifically, with many target neurons (*N* ≫ *S*), the rate at which a connection gains synapses grows linearly with the connection strength itself, 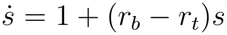 (Methods).^36, 37^ Thus, branching growth leads to the preferential attachment of synapses: if two neurons share many synapses, then their arbors are highly intertwined, and as they grow, they are likely to form an even stronger connection.^21, 38^

Preferential attachment, by itself, does not produce heavy-tailed distributions.^39^ The runaway growth of strong connections must be balanced by the creation of new, weak connections.^21^ Branching growth also provides this balance: as each cell grows, its tips discover new target neurons, thus forming new connections. In the limit of many target neurons (*N* ≫ *S*), mean-field analysis reveals that the number of synapses per connection approaches an analytic steady-state distribution (Methods),

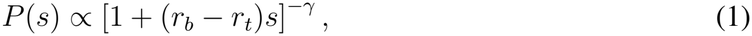

Where 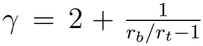. For strong connections, the tail of the distribution falls off as a power law *P* (*s*) ~ *s*^*−γ*^, with a scale-free exponent *γ* that depends only on a single parameter: the ratio *r*_*b*_*/r*_*t*_ between the rates at which neuronal tips branch and transition between target cells. Thus, as observed in simulations (Fig. 2b), faster branching or slower transitioning leads to the accumulation of synapses among a handful of strong connections, yielding a lower exponent *γ* and the emergence of a heavier tail (Fig. 2e).

We have seen that branching growth produces heavy-tailed connections, but can such a simple model describe real networks? The mean-field approximation in Eq. (1) only applies when branching is faster than transitioning (*r*_*b*_ *> r*_*t*_). To study the full range of parameters, we derive an exact solution for the distribution of connection strengths (Methods; Supplementary Information). Fitting the rates *r*_*b*_ and *r*_*t*_ to data (Methods), we find that the model accurately captures the connection strengths across the fly brain (Fig. 3a), with a rate of branching *r*_*b*_ = 0.62 greater than transitioning *r*_*t*_ = 0.40.^1, 2^ This accuracy extends to other species and stages of development. In the combined brain and nerve cord of the fly (Fig. 3b),^3^ the larval fly brain (Fig. 3c),^5^ the entire nervous system of the roundworm *C. elegans* (Fig. 3d),^6, 7^ the brain of the larval zebrafish (Fig. 3e),^8^ and the brain of the adult wasp *Megaphragma* (Fig. 3f),^4^ the model consistently matches the distributions of connection strength. The inferred ratio *r*_*b*_*/r*_*t*_ of branching to transitioning ranges from 0.45 in the wasp to 1.57 in the fly, reflecting the emergence of heavier tails characterized by rare, strong connections. Thus, despite significant differences in structure, function, and genetics, the strengths of real synaptic connections are consistently explained by minimal features of branching growth.

**Fig 3.**
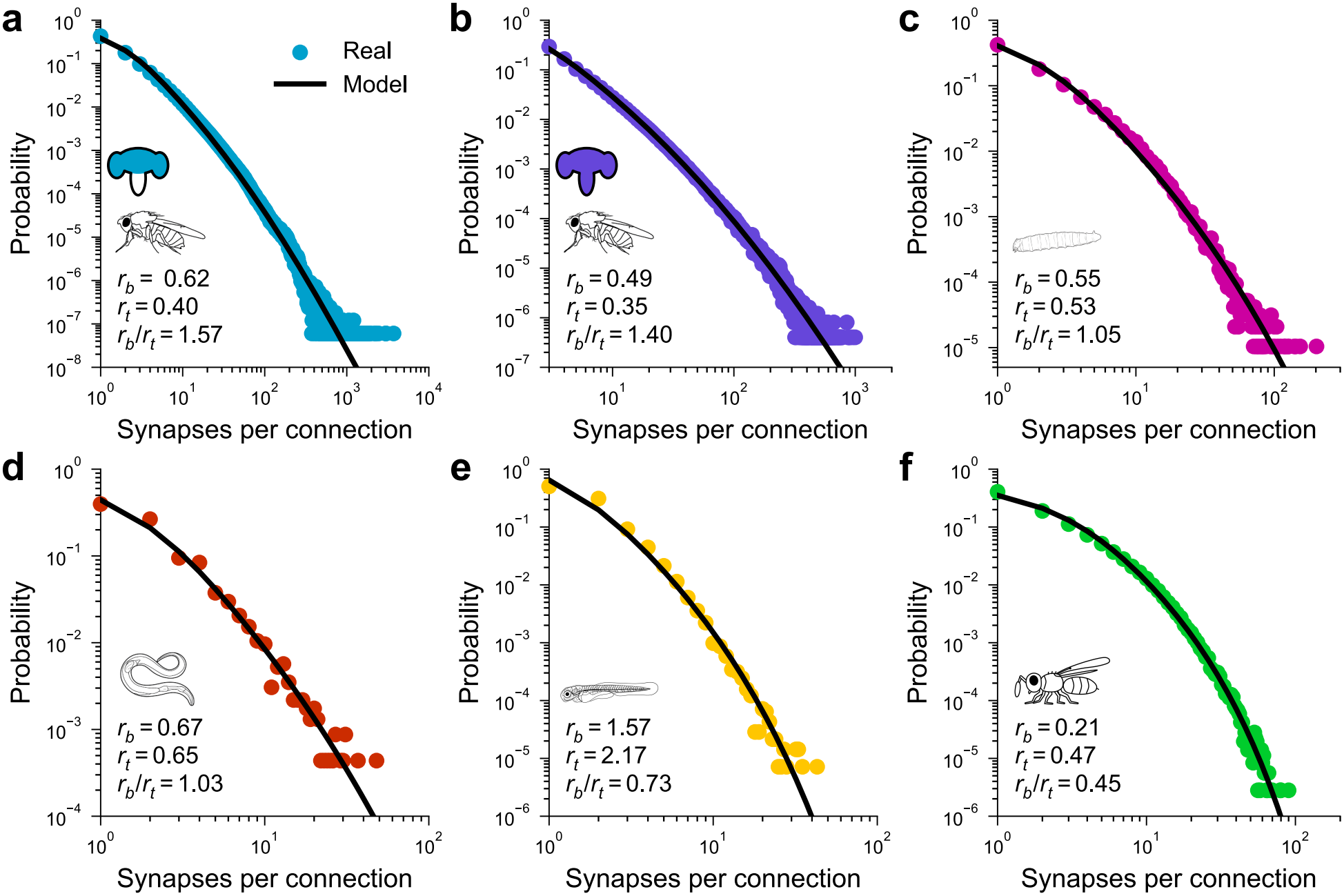
Branching dynamics reproduce real distributions of connection strength. Distributions of the number of synapses within connections in the adult *Drosophila* brain (**a**),^1,2^ adult *Drosophila* brain and nerve cord (**b**),^3^ larval *Drosophila* brain (**c**),^5^ nervous system of *C. elegans* (**d**),^6,7^ larval zebrafish brain (**e**),^8^ and adult *Megaphragma* wasp brain (**f**).^4^ Solid lines represent exact model predictions with parameters *r*_*b*_ and *r*_*t*_ fit to the measured distributions of synapses per connection (Methods).

### Linking connectivity to neuron morphology

At the core of the model is a mechanism linking network connectivity to the morphology of individual cells.^40^ As *r*_*b*_ increases, simulated neurons form more branches (Fig. 4a); and as *r*_*t*_ increases, neurons discover more target cells, thereby forming more connections (Fig. 4b; Methods).

**Fig 4.**
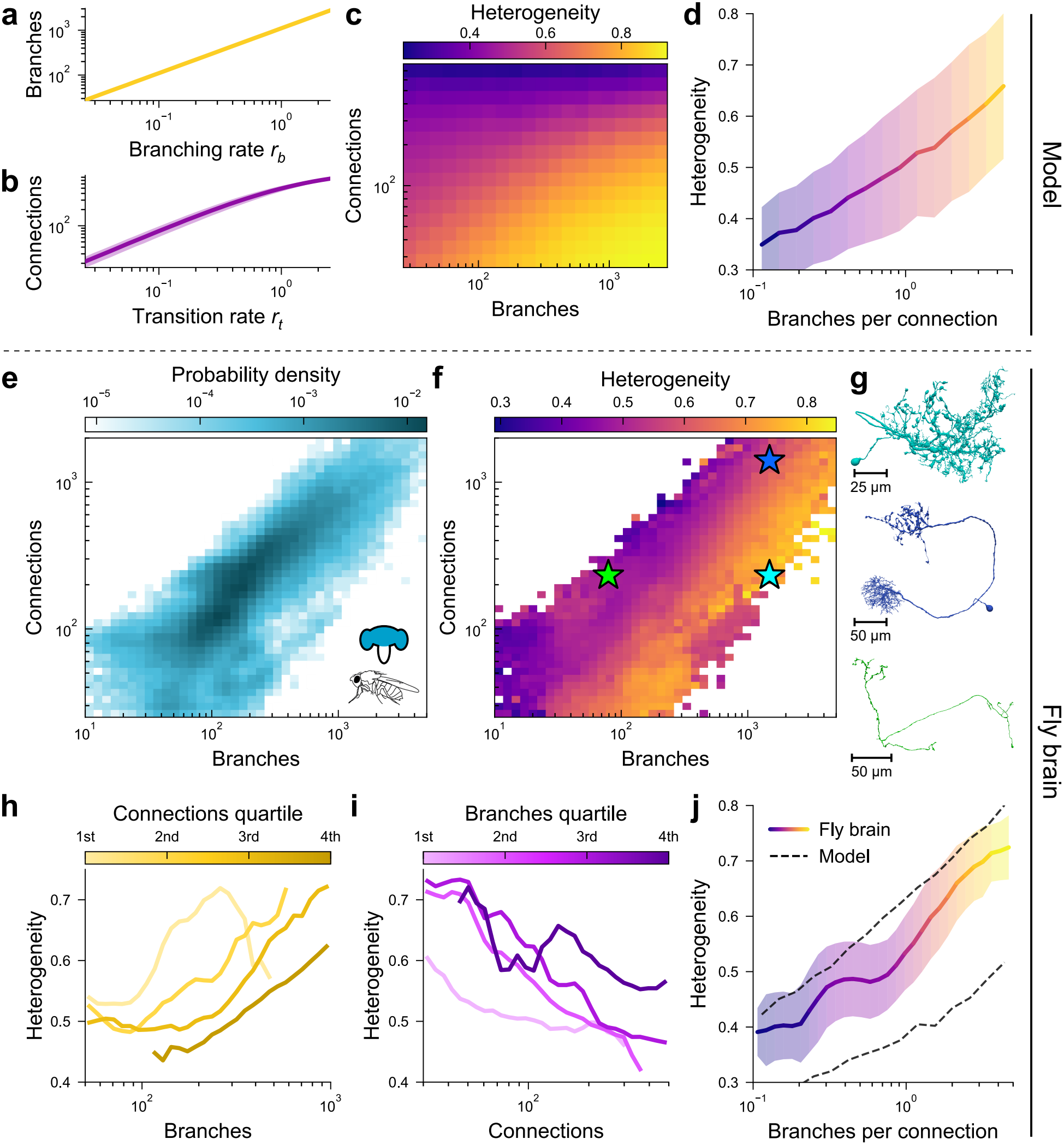
Relating heavy-tailed connectivity to the morphology of individual neurons. **a**, Number of branches formed by simulated neurons as a function of the branching rate *r*_*b*_. **b**, Number of connections as a function of the transition rate *r*_*t*_. In **a-b**, lines and shaded regions denote averages and standard deviations over simulated neurons. **c**, Heterogeneity in connection strengths as a function of the number of branches and connections averaged over simulated neurons. **d**, Connection heterogeneity versus the number of branches per connection for simulated neurons. Line and shaded region reflect averages and standard deviations over simulations. In **a-d**, statistics are computed over 100 simulations for each pair of rates *r*_*b*_ and *r*_*t*_, with *N* = 139, 255 target neurons and *S* = 1, 105 synapses to match the fly brain (Methods).^1,2^**e**, Distribution of neurons in the fly brain as a function of the number of branches and connections.^1,2^**f**, Average heterogeneity in connection strengths for individual neurons in the fly brain binned by branches and connections. **g**, Morphologies of three neurons in the fly brain with branches, connections, and heterogeneity indicated in **f. h-i**, Average connection heterogeneity versus the number of branches for individual neurons binned by connections (**h**) and versus the number of connections for individual neurons binned by branches (**i**). **j**, Average connection heterogeneity as a function of the number of branches per connection for individual neurons in the fly brain.^1,2^Solid line and shaded region represent averages and standard deviations over real neurons. Dashed lines illustrate model predictions from **d**.

Since connection heterogeneity increases with *r*_*b*_ and decreases with *r*_*t*_ (Fig. 2c), the model predicts that neurons should be more heavy-tailed if they have more branches or, perhaps counterintuitively, fewer connections (Fig. 4c). In this way, we have a direct relationship between the morphology of individual neurons—specifically, the number of branches per connection—and their heavy-tailed connectivity (Fig. 4d; Supplementary Information).

For each neuron in the fly brain, connectomic measurements provide access to the number of branch points as well as the number of undirected connections to other cells (Methods).^1, 2^ Since both quantities increase with neuron size, the numbers of branches and connections are tightly correlated, with the average cell maintaining 281 branches and 257 connections (Fig. 4e). Computing the heterogeneity in connection strengths for every neuron in the fly brain individually, we discover the relationship to branches and connections predicted by the model (Fig. 4f). We identify lamina intrinsic neurons as the primary exception to this pattern (Supplementary Information). Increasing the number of branches or decreasing the number of connections, while holding the other fixed, leads to neurons that are more densely branched (Fig. 4g). In turn, these densely branched neurons tend to construct connections that are more heterogeneous (Fig. 4h-i). Thus, across many different cell types and brain regions, as the number of branches per connection increases, the strengths of a neuron’s connections become more heavy-tailed (Fig. 4j), mirroring the predictions of the model (Fig. 4d).

### Connectivity and morphology across the fly brain

Thus far, we have studied neurons as a single collective. Yet the brain of every animal divides into regions that are associated with distinct circuit structures and neural functions.^41^ In the fly brain, nearly all neurons separate into 12 regions (Methods),^1, 2^ which include circuits responsible for vision (optic lobe),^42^ olfaction (antennal lobe),^43^ integration of sensory information (central complex),^44^ and learning and memory (mushroom body).^45^ Across these regions, the distributions of connection strength are consistently heavy-tailed (Fig. 5a). Fitting the analytic distribution [Eq. (1)] for each region individually, we infer rates of branching *r*_*b*_ and transitioning *r*_*t*_ that vary between parts of the brain (Fig. 5b-c). The fastest rates occur in the mushroom body, lateral horn, and superior neuropils, while the slowest correspond to the antennal lobe and gnathal ganglia. Despite this diversity, the minimal model of branching growth quantitatively reproduces the connection strengths in every region (Fig. 5a).

**Fig 5.**
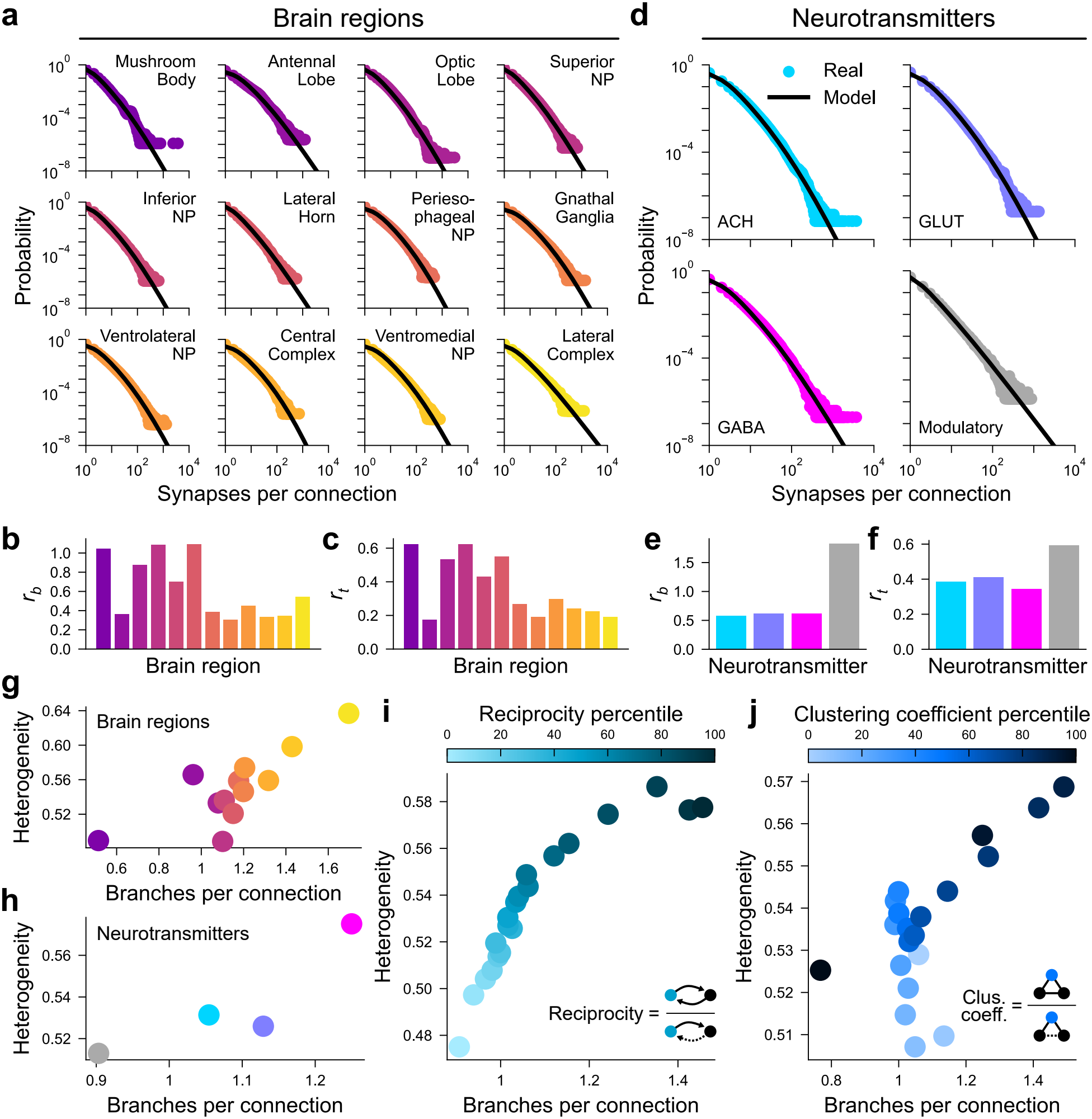
Heavy-tailed connectivity and morphology across the *Drosophila* brain. **a**, Distributions of the number of synapses within connections across 12 regions within the fly brain.^1,2^ Neurons are assigned to regions based on the locations of their synapses (Methods). Solid lines represent the exact model predictions fit to each region (Methods). Regions are ordered by average number of branches per connection. **b-c**, Inferred rates of branching *r*_*b*_ (**b**) and transitioning *r*_*t*_ (**c**) for different brain regions. **d**, Distributions of connection strength for neurons with different neurotransmitters and model predictions (solid lines). **e-f**, Inferred rates of branching (**e**) and transitioning (**f**) for different neurotransmitters. **g-h**, Heterogeneity in connection strengths versus the number of branches per connection averaged over neurons within each brain region (**g**) and for each neurotransmitter (**h**). **i-j**, Heterogeneity in connection strengths versus branches per connection averaged over neurons grouped by their reciprocity (**i**) and clustering coefficient (**j**).

Neurons also divide into natural categories based on the neurotransmitter they secrete. In the fly, acetylcholine produces excitatory interactions, gamma-aminobutyric acid (GABA) generates inhibitory interactions, glutamate is either excitatory or inhibitory, and multiple neurotransmitters have modulatory effects.^46^ Even with distinct roles in circuit function, neurons of each type build connections that are similarly heavy-tailed (Fig. 5d). Indeed, the same branching growth dynamics capture the connection strengths for all neurotransmitters, with modulatory neurons associated with faster rates of both branching and transitioning between cells (Fig. 5e-f).

To execute different functions, neurons maintain an array of structures,^19, 20^ which, as discussed previously, should impact their connectivity. Averaging across neurons within each brain region, we find that heterogeneity in connection strengths closely tracks the number of branches per connection (Fig. 5g), as predicted by branching growth (Fig. 4d). The mushroom body exhibits the fewest branches per connection and thus the lowest heterogeneity, while the lateral complex exhibits the most branches per connection and highest heterogeneity. Likewise, modulatory neurons tend to be more sparsely branched with homogeneous connections, while GABAergic neurons are more densely branched with heterogeneous connections (Fig. 5h).

Although we have focused on the strengths of individual connections, this wiring combines to form complex networks that guide the flow of information in the brain. Just as neurons with denser branching have more heterogeneous connections, one might expect the same morphology to impact the local topology of the network (Supplementary Information).^30^ If two neurons branch densely to form a strong connection in one direction, then with overlapping arbors they should be more likely to connect in the opposite direction.^47^ In the fly brain, we find that reciprocity—the fraction of a neuron’s neighbors that connect in both directions—correlates tightly with both the number of branches per connection and the heterogeneity in connection strengths (Fig. 5i).^22^ Similarly, if three neurons share two connections, then denser branching should increase the likelihood of the third connection, thus closing the triangle.^47^ In fact, neurons that branch more densely and connect more heterogeneously also tend to have higher clustering (Fig. 5j).^21^ Thus, by accounting for the branching growth of individual neurons, we can understand not only the emergence of strong connections, but also potentially the networks that they form.

## Discussion

In the brain of every animal mapped to date, a handful of strong connections dominate a majority of weak connections.^1–15^ Such heavy-tailed distributions typically arise from preferential attachment,^21, 36, 39^ yet it remains unclear how individual neurons implement this mechanism. The solution, we propose, lies in their branched structure: if two neurons share a strong connection, then as they grow and branch, they are likely to form new synapses, thus strengthening the connection.^38^ A minimal implementation of these dynamics, with only two free parameters, produces distributions of connection strength that quantitatively match those measured in different species, stages of development, brain regions, and cell types. Separately, the model predicts a relationship between the branched morphology of individual neurons and their heavy-tailed connectivity, which we confirm in the *Drosophila* brain.

The simplicity of the branching growth dynamics means that they should apply, in abstract, to most neurons in most animals. The model therefore provides a template to which additional biological details can be added.^18, 19, 48^ For example, neurons exist in physical space and grow under constraints on energetic and material resources.^40, 49–51^ Thus, as neurons grow, they are more likely to synapse onto neighboring cells and form tight clusters within short distances (Supplementary Information). Similarly, the growth of dendritic and axonal tips is not isotropic, but instead is biased by chemical signaling gradients.^52^ These gradients are critical for the formation of stereotyped circuits that rely on connections between specific cells.^32^ In addition to growth and synapse formation, neuronal tips retract, new tips branch from the existing arbor, and synapses are pruned.^53, 54^ Indeed, connections exhibit complex dynamics that are influenced by neural activity via plasticity mechanisms.^21, 28^ Finally, while we do not distinguish between dendritic and axonal tips, thus treating connections as symmetric, dendrites and axons grow under distinct demands on structure and function.^17, 55^ By separating the two, the model will naturally produce directed connections, a fundamental feature of every brain. Each of these details varies dramatically between animals and cell types. Despite these differences, we find that neuron branching explains the universal emergence of heavy-tailed connections.

## Methods

### Connectomic data

The connectomes analyzed in this paper were each published and are openly accessible (see Table 1 for summary statistics).^1–8^ All connectomes were sectioned and imaged at the synapse level using electron microscopy. The neurons and synapses were then traced using a mixture of manual labeling and automated image processing. For further experimental details concerning the adult *Drosophila* brain,^1, 2^ adult *Drosophila* brain and nerve cord,^3^ adult *Megaphragma* wasp brain,^4^ larval *Drosophila* brain,^5^ nervous system of *C. elegans*,^6, 7^ and larval zebrafish brain,^8^ see the respective references. We have made the lists of neurons and connections between them openly accessible in a common format (‘Data Availability’). The adult *Drosophila* brain and adult *Drosophila* brain and nerve cord are accessible using the Codex resource.^56^ The zebrafish connectome was obtained using the CAVE client;^8^ only proofread cells identified with somas as of July 1, 2026 were considered.

**Table 1.** Connectome summary statistics.

|  | Neurons | Undirected connections | Synapses |
|---|---|---|---|
| *Drosophila* brain<sup>1, 2</sup> | 1.4 × 10<sup>5</sup> | 1.6 × 10<sup>7</sup> | 7.7 × 10<sup>7</sup> |
| *Drosophila* brain and nerve cord<sup>3</sup> | 1.1 × 10<sup>5</sup> | 2.5 × 10<sup>6</sup> | 2.2 × 10<sup>7</sup> |
| *Megaphragma* brain<sup>4</sup> | 2.1 × 10<sup>4</sup> | 3.6 × 10<sup>5</sup> | 1.2 × 10<sup>6</sup> |
| Larval *Drosophila* brain<sup>5</sup> | 3.0 × 10<sup>3</sup> | 9.6 × 10<sup>4</sup> | 3.5 × 10<sup>5</sup> |
| *C. elegans* nervous system<sup>6, 7</sup> | 279 | 2.3 × 10<sup>3</sup> | 6.8 × 10<sup>3</sup> |
| Larval zebrafish brain<sup>8</sup> | 6.8 × 10<sup>4</sup> | 1.4 × 10<sup>5</sup> | 2.6 × 10<sup>5</sup> |

#### Connection strength distributions

For simplicity, we model connections as undirected. In empirical connectomes, the strength of a connection is therefore defined by the number of synapses shared by two neurons in either direction. Distributions run over connections with at least one synapse, with the exception of the adult *Drosophila* brain and nerve cord with connections starting at three synapses.^3^ For the globally shuffled null network, we randomize the assignment of all synapses among all connections in the network (Fig. 1b, *black*). For the neuron-level shuffled null network, we first shuffle synapses among connections for each neuron individually. Then, to avoid double-counting, for each connection we take the average of the connection strengths between the two neurons, rounded to the nearest integer (Fig. 1b, *gray*).

#### Neuron statistics

When analyzing the adult *Drosophila* brain in Fig. 5, to ensure sufficient statistics we focus on neurons with at least 25 undirected connections, which includes 92% of all neurons. Experiments assign each synapse to a brain region and neurotransmitter.^1, 2^ We assign each neuron to a brain region based on where the largest proportion of its synapses are located. Similarly, we assign each neuron to a neurotransmitter based on which neurotransmitter accounts for the largest proportion of its outgoing synapses. When calculating connection strength distributions for different brain regions and neurotransmitters (Fig. 5a,d), we include a connection if either of the corresponding neurons is included in the relevant subpopulation. To quantify the weight of the tail in a distribution, since variance diverges for power-law distributions *P* (*s*) ~ *s*^*−γ*^ with *γ* ≤ 3, a common measure is heterogeneity 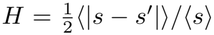. The denominator is the average connection strength ⟨*s*⟩ = Σ_*s*_ *P* (*s*)*s*, and the numerator is the average absolute difference in strengths 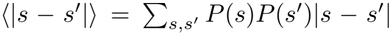. Heterogeneity is normalized to lie between *H* = 0 (uniform strengths) and *H* = 1 (maximally heavy-tailed).

### Model simulations

For model simulations (Figs. 2b-e and 4a-d), we use the Gillespie algorithm. At each step, we calculate the relative probabilities of branching, transitioning, and synapse formation for all tips before performing a weighted selection of a single event. We repeat this process until *S* synapses are formed. For a given choice of parameters, distributions and statistics are computed over 1,000 (Fig. 2b,e) or 100 (Fig. 2c,d and Fig. 4a-d) separate simulations.

### Analytic mean-field solution

As a neuron grows in the model, its connection strengths—that is, the synapse counts across target neurons—approach a steady-state distribution *P* (*s*). We derive this distribution analytically using a mean-field approximation in the regime *r*_*b*_ *> r*_*t*_.^36, 39, 57^Consider the dynamics of the number of neuron tips (random walkers) and synapses at target neuron *i*. Let *τ* be the time elapsed since *i* received its first tip, and let *x*_*i*_(*τ*) and *s*_*i*_(*τ*) denote the expected number of tips and synapses, respectively, at neuron *i* at time *τ*. The number of tips *x*_*i*_(*τ*) increases when any existing tips branch, decreases when any existing tip transitions to a new target neuron, and also increases when a tip arrives after transitioning from a different target neuron. The expected tip dynamics are therefore governed by the mean-field master equation,

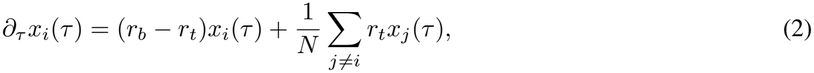

where *x*_*j*_(*τ*) is the expected number of tips at target neuron *j*.

In most networks, the number of potential synaptic partners *N* far exceeds the number of synapses *S* for any given neuron. In this limit (*N* ≫ *S*), the second term in Eq. (2) vanishes, such that the number of tips is governed entirely by the competing effects of local branching and transitioning. If branching is faster than transitioning (*r*_*b*_ *> r*_*t*_), then the first term in Eq. (2) leads to exponential growth in the number of tips,

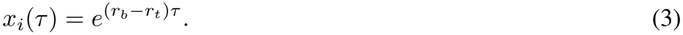

The number of synapses *s*_*i*_(*τ*) at target neuron *i* increases each time a tip forms a synapse. Without loss of generality, we set the rate of synapse formation to *r*_*s*_ = 1, yielding

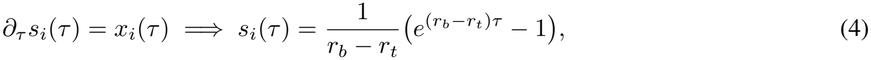

where we impose the initial condition *s*_*i*_(0) = 0. Inverting Eq. (4), we can compute the expected age *τ* (*s*) at which a target neuron has *s* synapses:

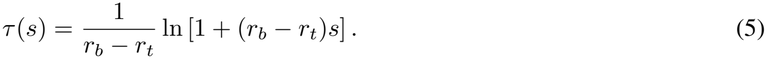

Combined across all neurons, the expected total number of tips *X*(*t*) increases exponentially due to branching, 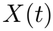, where *t* counts time since the start of the growth process. Additionally, the expected number of times that tips have transitioned *T* (*t*) up to time *t* grows at a rate proportional to *X*(*t*), such that

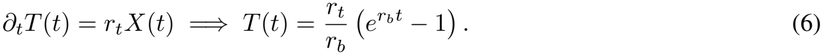

Under the mean-field approximation, the probability *P* (*s*_*i*_ ≥ *s*) that a randomly chosen target neuron *i* has at least *s* synapses is proportional to the number of target neurons with age at least *τ* (*s*). In the limit *N* ≫ *S*, every time a tip transitions, it lands on a new target neuron. Thus, the number of neurons with age at least *τ* (*s*) at time *t* is proportional to the total number of times tips have transitioned up to time *t* − *τ* (*s*). Therefore, letting *τ*_*i*_ denote the age of a random target neuron *i*, we have

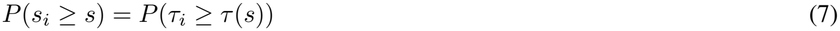

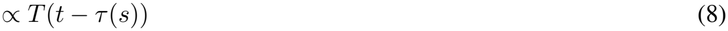

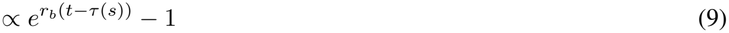

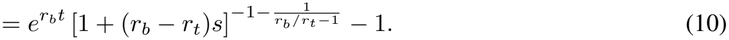

Since *P* (*s*) = −*∂*_*s*_*P* (*s*_*i*_ ≥ *s*), we obtain the analytic steady-state distribution in Eq. (1).

### Exact solution

We derive a recurrence relation for the steady-state connection strength distribution *P* (*s*) that is exact for all values of *r*_*b*_ and *r*_*t*_. Let *x*_*i*_(*τ*) and *s*_*i*_(*τ*) be the numbers of tips and synapses, respectively, at target neuron *i* at time *τ* since the neuron received its first tip. Let *p*_*τ*_ (*x, s*) denote the joint probability that *x*_*i*_(*τ*) = *x* and *s*_*i*_(*τ*) = *s*. In the limit *N* ≫ *S*, this probability obeys the master equation,

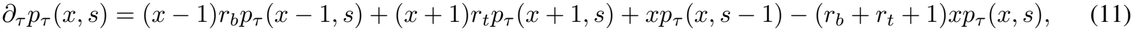

where the first term arises from branching, the second term from transitioning, the third from synapse formation, the final term accounts for loss of probability, and we have set *r*_*s*_ = 1.

Following the previous section, the expected number of target neurons that have received at least one tip at time *t* since the beginning of growth is 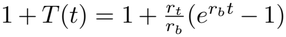. Thus, the expected number of target neurons with age between *τ* and *τ* + *dτ* is

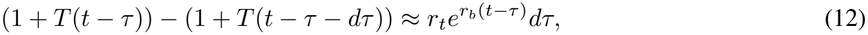

where the approximation holds for *dτ* ≪ 1. Normalizing and taking the long-time limit (*t* → ∞), the density of target neuron ages approaches

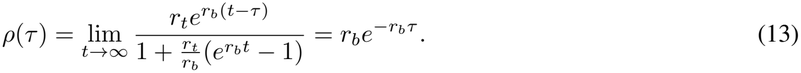

The probability that a randomly-chosen target neuron has *x* tips and *s* synapses approaches the steady-state distribution,

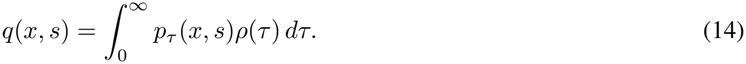

Multiplying the master equation by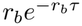 and integrating over *τ*, we arrive at the recurrence relation,

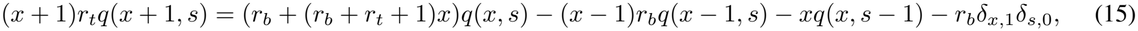

where *δ* is the Kronecker delta. Summing over all numbers of tips, the distribution of connection strengths is given by 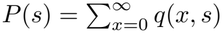. We confirm that this exact solution agrees with simulations (Supplementary Information).

### Model fitting

To fit the exact connection strength distribution to those measured in connectomes, we compute the rates *r*_*b*_ and *r*_*t*_ using orthogonal distance regression of log *P* (*s*) with log *s*. For each combination of *r*_*b*_ and *r*_*t*_, we compute the exact distribution *P* (*s*) using the recurrence relation in Eq. (15).

### Computing morphological observables

The model predicts that the heterogeneity of a neuron’s connection strengths should depend on two morphological quantities: the number of branches and connections [Fig. 4c-d]. Here, we analytically derive the mean-field number of branches and connections for a model neuron. At time *t*, the number of branches is *B*(*t*) = *X*(*t*) − 1, where 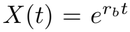 is the total number of neuron tips (random walkers). Meanwhile, in the limit *N* ≫ *S*, the number of connections at time *t* is equal to *C*(*t*) = *T* (*t* − *τ* (1)) + 1, where *T* (*t*) is the total number of transitions up to time *t* [Eq. (6)] and *τ* (1) is the average age at which each target neuron receives its first synapse [Eq. (5)].

All that remains is to compute the total time *t*_*f*_ that a neuron grows before forming *S* synapses. The number of synapses grows exponentially in proportion to the number of tips:

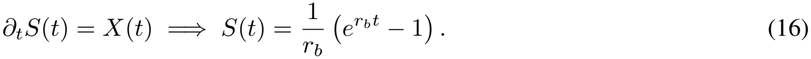

Inverting this equation, the average duration of growth is 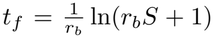. The total number of branches at the end of the growth process is given by

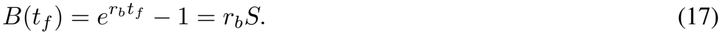

Similarly, the total number of connections is

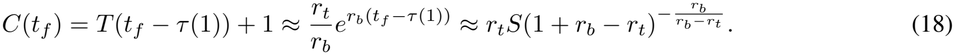

We therefore arrive at an analytic expression for the number of branches per connection that depends only on the rates of branching and transitioning:

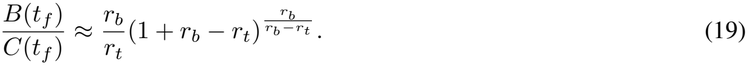

For neurons with more branches per connection, the ratio *r*_*b*_*/r*_*t*_ tends to be larger, which, in turn, leads to more heterogeneous connection strengths.

## Data Availability

The data analyzed in this paper are openly available at github.com/brycelowden/Physical-heavy-tailed.

## Code Availability

The code used to perform the analyses in this paper is openly available at github.com/brycelowden/Physical-heavy-tailed.

## Supplementary Information

Supplementary text and figures accompany this paper.

## Acknowledgments

We thank Joe Howard, Dmitri Chklovskii, Erik Schomburg, Stephanie Palmer, and Jack Momeyer for helpful discussions. B.W.L. acknowledges support from the Yale College Dean’s Office.

C.W.L. acknowledges support from the National Institutes of Health (NIH/NIGMS R35GM160188) and the Wu Tsai Institute at Yale University. J.M.B. acknowledges support from the Physics, Engineering, and Biology Program at Yale University.

## Author Contributions

B.W.L., C.W.L., and D.A.C. conceived the project; B.W.L., C.W.L., and A.K. designed the models; B.W.L. and A.K. performed the analysis with help from J.M.B.; and B.W.L. and C.W.L. wrote the manuscript and Supplementary Information with input from D.A.C., A.K., and J.M.B.

## Corresponding Author

Correspondence and requests for materials should be addressed to C.W.L.

