## Supplementary Information for "Branching neurons produce rare, strong connections"

#### Contents



| | | |
| --- | --- | --- |
| **1** | **Introduction** | **2** |
| **2** | **Confirmation of exact solution** | **2** |
| **3** | **Transition networks** | **3** |
| **4** | **Lamina intrinsic neurons** | **6** |
| **5** | **Branches and neuron length** | **7** |
| **6** | **Additional network properties** | **7** |
| | **References** | **10** |

### 1 Introduction

In this Supplementary Information, we provide extended analysis and discussion to support the results in the main text. In Sec. 2, we confirm the exact connection strength distribution derived in the main text against model simulations, and show that it matches the mean-field distribution when $r_b/r_t$ is large. In Sec. 3, we explore the impact of restrictions on the growth dynamics. In Sec. 4, we investigate a population of neurons that deviate from the predicted relationship between connection heterogeneity and neuron morphology. In Sec. 5, we explore branches per length as an alternative morphological observable. In Sec. 6, we analyze the relationship between branches per connection, connection heterogeneity, and network topology.

### 2 Confirmation of exact solution

In the main text, we use a master equation approach to solve for the exact distribution $P(s)$ of connection strengths in the model of branching growth. In the limit of many more target neurons than synapses ($N \gg S$), we obtain the distribution

$$P(s) = \sum_{x=0}^{\infty} q(x, s), \tag{S1}$$

where $q(x, s)$ is determined by the recurrence relation

$$(x+1)r_t q(x+1, s) = (r_b + (r_b + r_t + 1)x)q(x, s) - (x-1)r_b q(x-1, s) - xq(x, s-1) - r_b \delta_{x,1}\delta_{s,0}, \tag{S2}$$

with $q(x, s) = 0$ for $x < 0$ or $s < 0$. After normalizing over strengths $s \geq 1$, this distribution matches simulations exactly across a wide range of rates $r_b$ and $r_t$ (Fig. S1).

In the main text, we also derive an analytic connection strength distribution using a mean-field approximation.[3–5] For $r_b > r_t$ and $N \gg S$, we obtain the distribution

$$P(s) \propto [1 + (r_b - r_t)s]^{-\gamma} \tag{S3}$$

where $\gamma = 2 + \frac{1}{r_b/r_t - 1}$. As the ratio of rates $r_b/r_t$ grows, we confirm that the mean-field analytic distribution matches both the exact solution and simulations (Fig. S2).

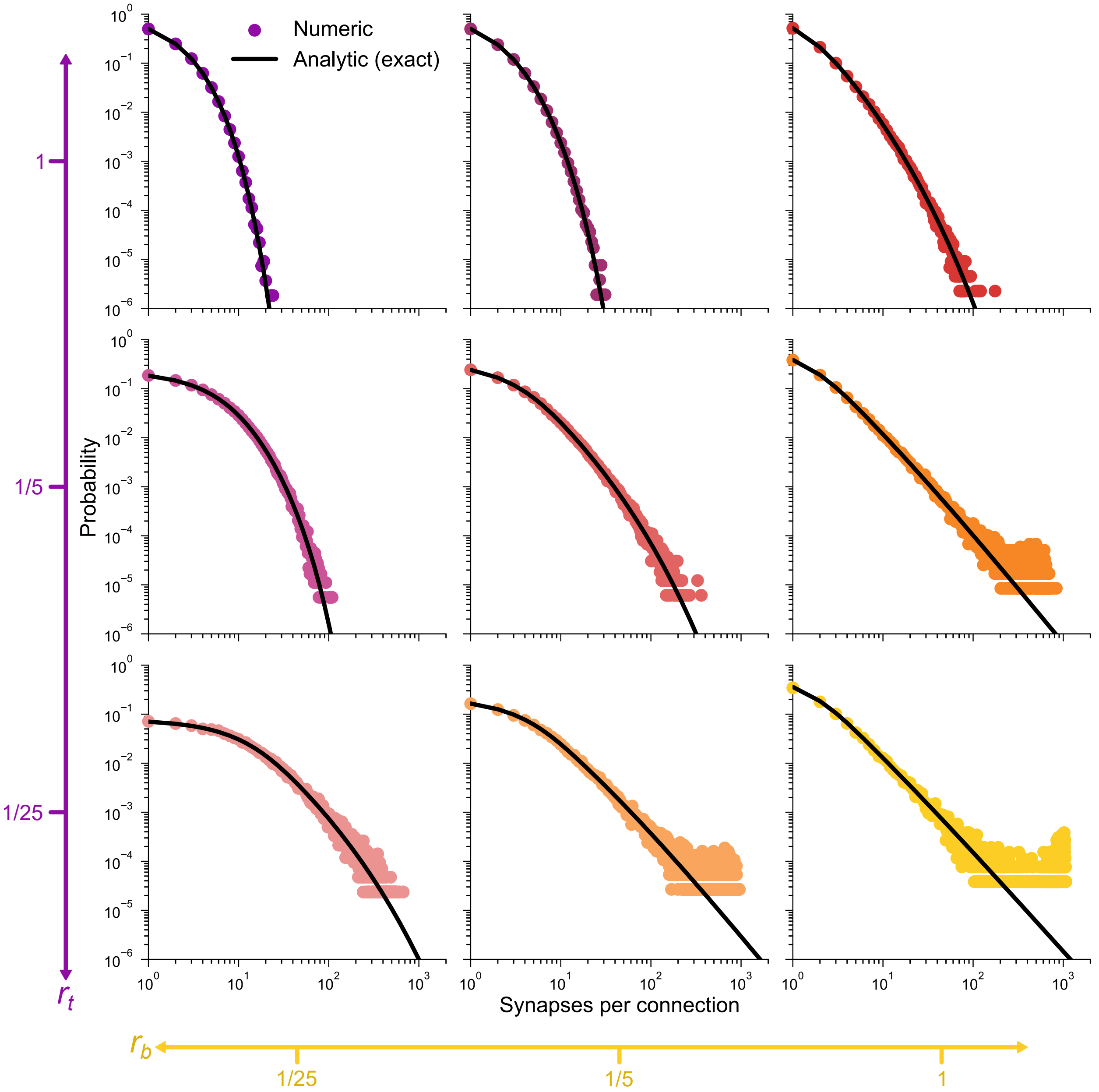


**Fig. S1 | Exact model solution.** Distributions of connection strength for different branching and transition rates. Points are from simulations, solid lines are exact predictions [Eq. (S1)]. We use $N = 139,255$ target neurons and $S = 1,105$ synapses to match the statistics of the adult Drosophila brain.[1,2]

#### 3 Transition networks

In the main text, neuron tips transition randomly between all $N$ target neurons. One can visualize this process as a random walk on an all-to-all network in which nodes are target neurons

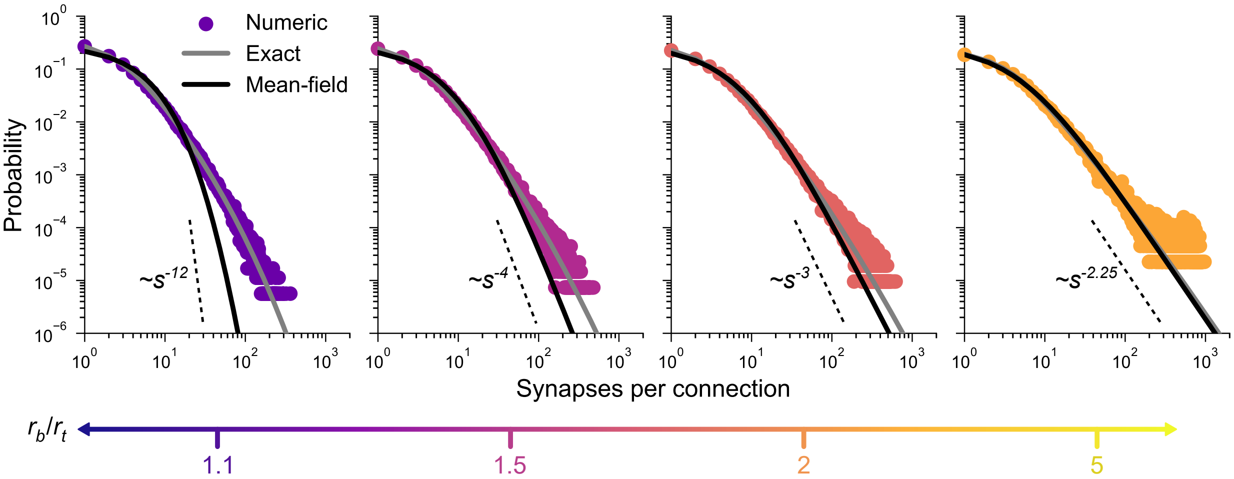


**Fig. S2 | Comparing exact and mean-field distributions.** Distributions of connection strength for increasing ratios of branching to transitioning $r_b/r_t$. Points are from simulations, solid lines are exact (gray) and analytic mean-field (black) predictions [Eq. (S1) and Eq. (S3), respectively]. Dashed lines reflect power laws with the mean-field exponent $\gamma = 2 + \frac{1}{r_b/r_t - 1}$. We use $N = 139,255$ target neurons and $S = 1,105$ synapses to match the statistics of the adult Drosophila brain.[1,2] Branching occurs at a fixed rate $r_b = 0.25$.

and edges indicate the allowed transitions. In real brains, some transitions are favored over others due to physical distance, chemical gradients, and other biophysical factors. Including these constraints leads to random walks on structured networks. Here, we investigate how the network structure of allowed transition impacts the distribution of connection strengths that emerges.

To begin, we consider the impact of the density of allowed transitions. We generate an Erdös-Rényi random network in which each edge (allowed transition) appears with fixed probability, which is known as the density of the network.[6] As we decrease the number of allowed transition, we find that the distribution of connection strengths is highly robust (Fig. S3a). With only 0.01% of the allowed transitions, the distribution of connection strength closely matches that in our original model, with 100% of the allowed transitions.

Another feature of brain networks is small-world structure, in which the average path between neurons is short.[7] To investigate the impact of small-world structure, we consider transition networks defined by the Watts-Strogatz model.[8] Specifically, we begin with a ring

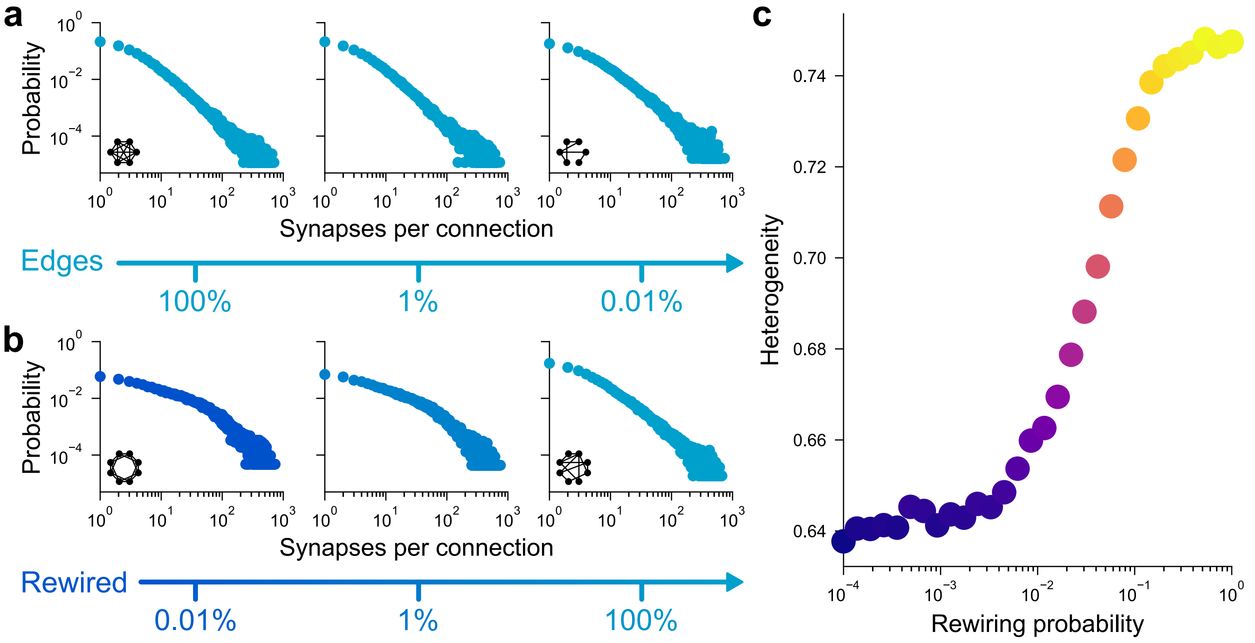


**Fig. S3 | Model simulations on different transition networks.** **a**, Connection strength distributions for neuron growth with tip dynamics defined by random walks on Erdös-Rényi random graphs with different network densities. As in the main text, simulations include $N = 139,255$ target neurons and $S = 1,105$ synapses. We fix $r_b = 0.25$ and $r_t = 0.1$. For each network density, connection strength distributions are combined over 1000 simulations on different networks. **b**, Connection strength distributions for tips randomly walking on Watts-Strogatz graphs with different fractions of edges rewired. In the initial ring graph, each target neuron shares a transition edge with its ten nearest neighbors (five on each side). All other parameters match those in **a**. **c**, Heterogeneity in connection strengths as a function of the number of rewired edges in Watts-Strogatz graphs. Points are averaged over 1000 simulations.

lattice in which all $N$ target neurons are placed on a circle and linked with their ten nearest neighbors (five to the left and five to the right). Each edge is then rewired at random with a fixed probability. As the rewiring probability increases, the average path length decreases and the network approaches an Erdös-Rényi graph. We find that the connection strength distribution changes depending on the rewiring probability (Fig. S3b). For low rewiring probabilities, the allowed transitions form a tightly-clustered ring lattice, which leads to a decrease in connection heterogeneity (Fig. S3c). By contrast, as the rewiring probability increases, the transitions approach a random network, and we recover the high heterogeneity of the original model (Fig. S3c). Future work can explore how different networks of allowed transitions impact the

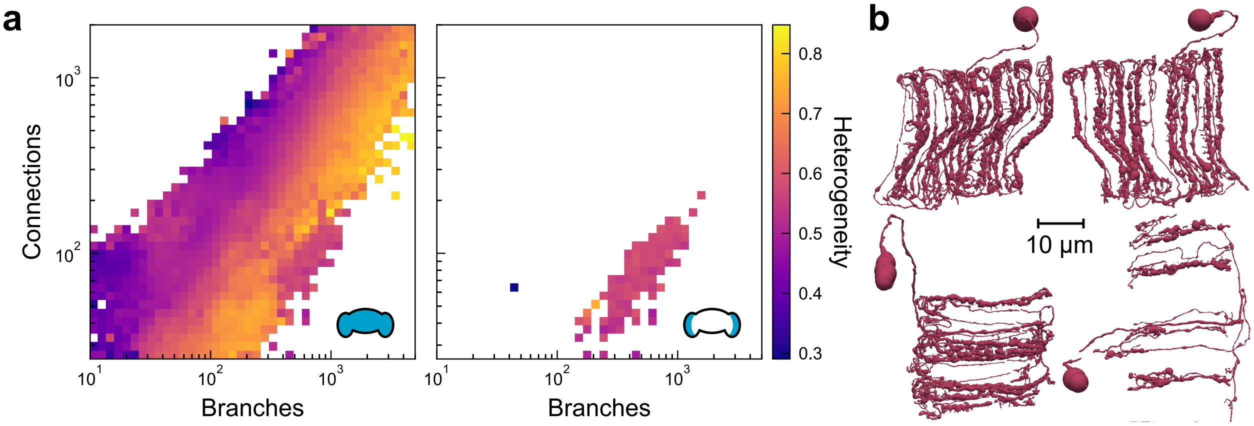


**Fig. S4 | Outliers for predicted relationship between connectivity and morphology.** **a**, Heterogeneity in connection strengths for individual neurons in the adult *Drosophila* brain as a function of branches and connections.[1,2] Left plot includes all neurons and right plot only includes lamina intrinsic neurons. **b**, Visualizations of four randomly-chosen lamina intrinsic neurons.

distributions of connection strength that emerge.

#### 4 Lamina intrinsic neurons

In the main text, we examine the dependence of connection heterogeneity on neuron morphology (specifically, the number of branches and connections). In the adult *Drosophila brain*, we confirmed that connection heterogeneity increases as the number of branches increases or the number of connections decreases (Fig. S4a, *left*). Cutting against this trend is a single region within the space of morphologies (from approximately 30 to 200 connections and 300 to 1000 branches) in which neurons have low connection heterogeneity. Using the Codex resource,[9] we discovered that many of these outliers are lamina intrinsic neurons, peripheral cells that are implicated in visual motion detection (Fig. S4a, *right*).[10] We can understand the source of this discrepancy by visualizing the morphology of the lamina intrinsic neurons. Many of these neurons have a specific space-filling structure (Fig. S4b), which leads to a very large number of branches per connection.

#### 5 Branches and neuron length

From the analytic prediction in Eq. (S3), one can see that the distribution of connection strengths becomes more heavy-tailed as the power-law exponent $\gamma$ decreases, which corresponds to an increase in the ratio $r_b/r_t$ of branching to transitioning. To test this relationship in real neurons, we focused on two observables: the number of branches (which increases with $r_b$) and the number of connections (which increases with $r_t$). We then confirmed that the number of branches per connection scales closely with the heterogeneity of a neuron's connection strengths in the adult *Drosophila* brain.[1,2]

Here, we investigate whether the total length of a neuron, rather than its number of connections, also predicts connection heterogeneity. As in the main text, we restrict to neurons with at least 25 connections to ensure sufficient statistics. We find that the majority of neurons are between 0.3mm and 1.0mm in total length and have 50–200 branches, with a tight correlation between these two quantities (Fig. S5a). However, we do not observe a clear gradient in the heterogeneity of connection strengths within the region of allowed lengths and branches (Fig. S5b). Instead, connection heterogeneity tends to increase with both the number of branches and the total length of a neuron. Indeed, we observe only a weak increase in heterogeneity as a function of the number of branches per unit length (Fig. S5c). This further motivates the number of branches per connection as the relevant morphological quantity in relation to connection heterogeneity.

#### 6 Additional network properties

In the main text, we analyze the relationship between connection heterogeneity, neuron morphology, and two network properties: reciprocity and clustering. Here, we investigate nine additional properties of network topology. First, we quantify the distance of different neurons to the sensory periphery using a stochastic spreading process.[11] Following previous analysis,[12] we define two distances: one from the visual periphery and one from the olfactory periphery (Fig. S6a-b). Next, we examine the ratio of incoming to outgoing connections for individual neurons (Fig. S6c). We then turn to measures of centrality:[13] closeness centrality quantifies how

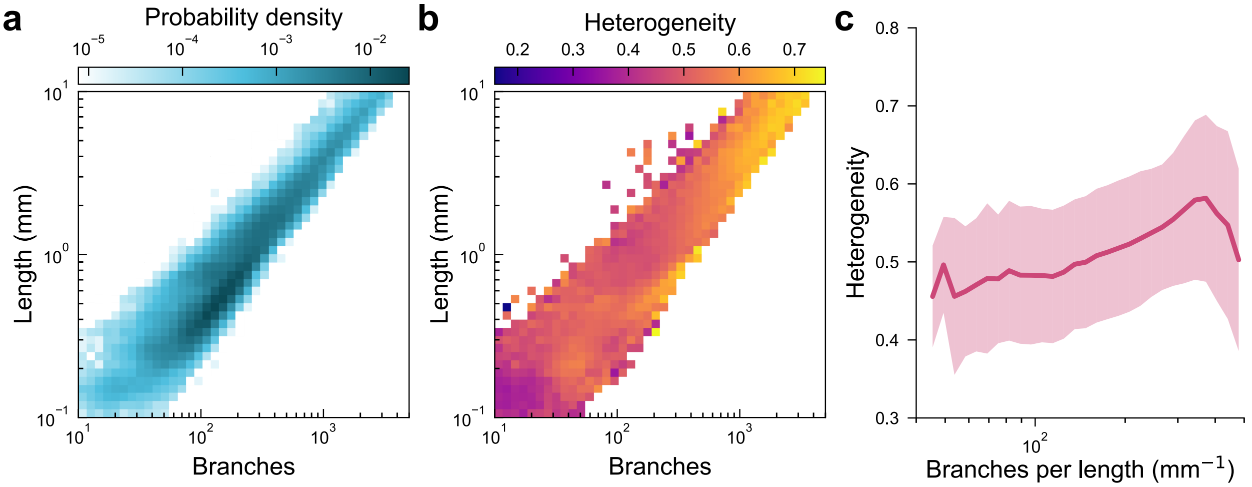


**Fig. S5 | Connection heterogeneity and branches per length.** **a**, Density of neurons in the adult *Drosophila* brain as a function of the number of branches and total length.[1,2] **b**, Heterogeneity in connection strengths for individual neurons as a function of branches and total length. **c**, Connection heterogeneity as a function of branches per unit length. Solid line and shaded region indicate average and standard deviation across neurons for a given value of branches per length.

far each neuron is from the others, while betweenness centrality quantifies the involvement of a neuron in shortest paths in the network (Fig. S6d-e). A neuron's k-shell index quantifies how long it survives during repeated pruning of peripheral nodes (Fig. S6f).[14] We rank neurons based on importance using the hyperlink-induced topic search (HITS) algorithm,[15] which provides both a hub and authority score to each neuron (Fig. S6g-h). Lastly, we investigate the importance of neurons using the PageRank algorithm (Fig. S6i).[16] Each of these analyses reinforce the relationship between the heterogeneity of a neuron's connections and its number of branches per connection. However, most of these network properties appears uncorrelated with connection heterogeneity and branches per connection. This motivates future investigations into reciprocity and clustering as key network properties associated with heavy-tailed connectivity.

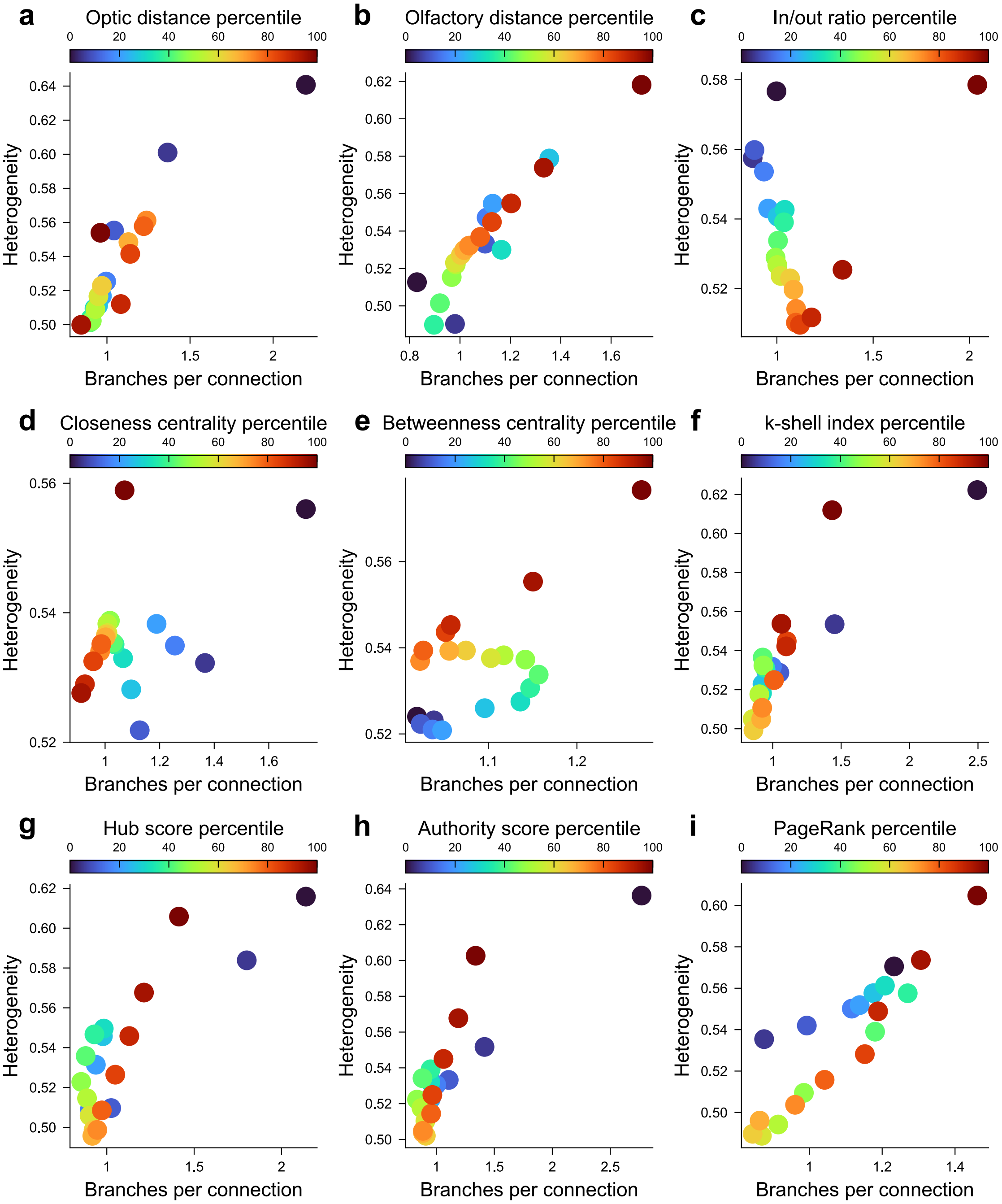


**Fig. S6 | Network properties and neuron statistics. a-i**, Connection heterogeneity versus branches per connection across neurons in the adult *Drosophila* brain.[1,2] In each panel, neurons are sorted into quantiles based on a different network quantity: distance from optic periphery (**a**), distance from olfactory periphery (**b**), ratio of incoming to outgoing connections (**c**), closeness centrality (**d**), betweenness centrality (**e**), k-shell index (**f**), hub (**g**) and authority (**h**) scores from HITS algorithm, and PageRank (**i**).
